# NLRP6 controls West Nile virus infection in mice

**DOI:** 10.64898/2026.12.02.770830

**Authors:** Tingting Geng, Zihuan Wang, Brendan Feng, Erol Fikrig, Penghua Wang

## Abstract

The NLR family pyrin domain containing 6 (NLRP6) may regulate host defense against microbial pathogens in an inflammasome-dependent and -independent manner. It restricts RNA virus infection in the intestine and liver by inducing inflammasome signaling and type I/III interferons (IFN-I/III). However, the role of NLRP6 in systemic viral infection has not been reported. Here, we report a crucial role for NLRP6 in controlling West Nile virus (WNV) infection systemically. *Nlrp6*^−/−^ mice succumbed to lethal WNV infection more rapidly than wild-type mice, with/without prior co-housing to equilibrate intestinal microbiota. Knockout of caspase-1 (*Casp1*^−/−^) rendered mice more susceptible too. *Nlrp6*^−/−^ mice presented higher viral loads in the peripheral tissues and brain, lower expression of IFN-I mRNA in the blood leukocytes on Day 1 after infection, but higher on Day 3 and after. These results suggest that NLRP6 controls systemic WNV infection via both the inflammasome signaling and early IFN-I responses.

## INTRODUCTION

The Nucleotide Oligomerization Domain (NOD) Like Receptors (NLRs) constitute a large family of Pattern Recognition Receptors (PRRs) that recognize Pathogen Associated Molecular Patterns (PAMPs) and host-derived Damage-Associated Molecular Patterns (DAMPs). NLRs play diverse roles ranging from inflammasome signaling/cytokine production, transcription of Major Histocompatibility Complex (MHC) class I and class II genes, spermatogenesis, embryogenesis, to autophagy ^1^. Among all the NLRs, NLRP6 is unique in several aspects. It is predominantly expressed in intestinal epithelial cells, a bit in the liver, and to a much less extent in the other tissues ^2,3^. NLRP6 recognizes chemically unrelated PAMPs, including long double-stranded (ds) viral RNA ^3,4^ and bacterial lipoteichoic acid (LTA) ^5^, and forms inflammasomes together with Apoptosis-Associated Speck-like Protein Containing a CARD (ASC) and caspase-1/11, leading to pyroptosis, maturation and secretion of interleukin (IL) 18/Iβ ^6^. NLRP6 also regulates diverse inflammasome-independent cellular signaling pathways, including Mitochondrial Antiviral Signaling Protein (MAVS), Nuclear Factor-κB (NF-κB), and Mitogen-Activated Protein Kinase (MAPK) etc. ^7^.

In terms of physiological functions, the NLRP6 inflammasome is crucial for maintaining intestinal commensal microbial homeostasis, mucosal self-renewal, epithelial proliferation, and mucus secretion ^8–12^, while the same signaling pathway may contribute to severe colonic inflammation following *Citrobacter rodentium* infection ^13^. NLRP6 has also been shown to regulate bacterial pathogenesis beyond the intestine. On one hand, NLRP6 promotes systemic bacterial infection by inhibiting antibacterial NF-κB signaling and inflammatory responses ^14^, by enhancing Receptor-Interacting Serine/Threonine-Protein Kinase 1 (RIPK1)–dependent necroptosis ^15^, or by activating inflammasome-caspase-11 upon binding by LTA ^5^. NLRP6 favors bacterial infection in the lung by inhibiting neutrophil recruitment and bactericidal activity while promoting inflammatory cell death ^16,17^, and promotes hyperinflammation and bacterial dissemination during cecal-ligation-and-puncture (CLP)–induced polymicrobial sepsis ^18^. On the other hand, NLRP6 protects host against *Klebsiella pneumoniae* infection via neutrophil influx and CXC-chemokine production ^19^, against microvascular thrombosis in CLP–induced sepsis by inducing TGF-Beta Activated Kinase 1 Binding Protein 1 (TAB1) degradation and thus downregulation of NF-κB ^20^.

In contrast to the large body of literature on NLRP6 function in bacterial infection, there are limited studies on the role of NLRP6 in viral infection. We have shown that NLRP6 recognizes double-stranded viral RNA (dsRNA) via an RNA helicase, DHX15 (DEAH-Box Helicase 15). Upon binding by long dsRNA, NLRP6 activates MAVS signaling and type I/III interferon (IFN) responses to limit enteric RNA virus [e.g., (+) ssRNA virus, Encephalomyocarditis Virus and Murine Norovirus 1] infection in the intestine independently of the inflammasome signaling ^3^. More recently, NLRP6 was demonstrated to control Murine Hepatitis Virus (MHV), a (+) ssRNA virus] infection in the liver via both the inflammasome and MAVS signaling ^4^. However, the role of NLRP6 in systemic viral infection has not been reported. Here, we report a role for NLRP6 in West Nile Virus (WNV) infection, a mosquito-borne (+) ssRNA virus that infects multiple peripheral tissues and the central nervous system, causing lethal encephalitis ^21^. *Nlrp6*-deficient (*Nlrp6*^−/−^) mice succumb to lethal WNV infection more rapidly and present more viral loads systemically than wild-type mice, with/without prior co-housing to equilibrate the intestinal microbiota. Knockout of an inflammasome signaling component downstream of NLRP6, caspase-1 (*Casp1*^−/−^), renders mice more susceptible to lethal WNV infection too. NLRP6 signaling contributes to early IFN-I expression by the blood leukocytes (Day 1 after infection). These results suggest that NLRP6 controls systemic WNV infection via both the inflammasome signaling and an early IFN-I response.

## RESULTS

### NLRP6 Protects Mice Against Lethal WNV Infection

In nature, mosquitoes carry and transmit WNV into the skin epidermis when feeding on a host. We infected age- and -sex matched wild-type (WT) C57/BL6 and *Nlrp6*^−/−^ mice with a lethal dose of WNV via the footpad, an established method that partly mimicking natural WNV transmission ^22,23^. WT mice began to succumb to WNV infection from Day 9 post infection (*p.i*.) and ∼ 63% survived by Day 13 *p.i*. However, *Nlrp6*^−/−^ mice started to die from Day 7 *p.i*., and 100% succumbed to WNV infection by Day 11 *p.i.* (Fig.1a). The intestinal microbial ecology of *Nlrp6*^−/−^ mice is different from that of WT mice ^9^, which could impact antiviral immunity systemically. We therefore cohoused mice for 4 weeks before WNV infection, which fully equilibrated the intestinal microbiota between WT and *Nlrp6*^−/−^ mice ^3^. Co-housed *Nlrp6*^−/−^ mice still succumbed to WNV more rapidly and with a higher mortality rate than co-housed WT mice. There was no difference between co-housed and separately housed WT mice (Fig.1b). These results suggest that NLRP6 protects mice against WNV infection independently of gut microbiota. We next investigated if the NLRP3 inflammasome plays a role in WNV infection. The NLRP3 inflammasome is a critical host immune defense against a broad spectrum of microbial infections, including bacterial, fungal, and viral infections ^24,25^. However, co-housed *Nlrp3*^−/−^ mice presented the same mortality kinetics and rate as co-housed WT (Fig.1c). Notably, co-housed *Nlrp3* and *Nlrp6* gene double knockout animals (*Nlrp3/6*^−/−^) were as susceptible as *Nlrp6*^−/−^, both more susceptible than WT (Fig.1d). These results further strengthen the microbiota-independent and unique role of NLRP6 in the host defense to WNV.

NLRP6 can bind viral dsRNA, then elicit MAVS signaling to upregulate type I/III IFNs and/or inflammasome signaling to activate caspase-1and secretion of IL-1β/IL-18 ^3,4^. Both MAVS and caspase-1 have been shown to be essential for the control of WNV infection in mice ^26,27^. We also found that *Casp1*^−/−^ mice succumbed to WNV infection earlier and faster than WT mice (Fig.1e).

### NLRP6 controls systemic WNV infection

WNV disseminates from the skin to lymph nodes, then via the blood circulation to the liver, lung, heart, spleen, and central nervous system ^28^. We first quantified viral RNA in the whole blood cells (RNA viremia) by quantitative RT-PCR and observed higher RNA viremia in *Nlrp6*^−/−^ mice than WT mice with/without co-housing on Days 1 and 3 *p.i*., representing the early and peak of viremia respectively (Fig.2a, c). This was further confirmed by a plaque-forming assay that measures infectious virions (Fig.2b). Consistently, the viral loads in the heart, liver, spleen, and brain of *Nlrp6*^−/−^ mice were higher, compared to those in WT mice, on Days 6 and 7 *p.i*. (Fig.2d-f).

### NLRP6 Contributes to An Early Type I IFN Response

The above dataset suggests that NLRP6 controls WNV infection in the early stage of infection, when type I IFNs are the primary antiviral mechanism ^29^. To this end, we quantified IFN mRNA levels in blood cells by quantitative RT-PCR. We noted that *Ifna* and *Nlrp3* expression levels were lower on Day 1 *p.i*., in *Nlrp6*^−/−^ than those in WT mice. A similar trend was observed for *Ifnb1* (Fig.3). However, in the later viremic stage (Days 3 and 5 *p.i*.), IFN-I and *Nlrp3* mRNA levels were higher in *Nlrp6*^−/−^ mice, so was a proinflammatory cytokine, interleukin 6 (*Il6*). In *Nlrp6*^−/−^ brain, IFN-β mRNA and protein levels were comparable to those in WT brain (Fig.4a, b), while inflammatory mediators C-C motif chemokine ligand 5 (*Ccl5*) and *Il1b* were higher on Day 6 *p.i.* (Fig.4c). Consistently, CD45^+^ immune cells were significantly more in *Nlrp6*^−/−^ brain on Day 6 *p.i.* (Fig.4d, e).

**Fig. 1.**
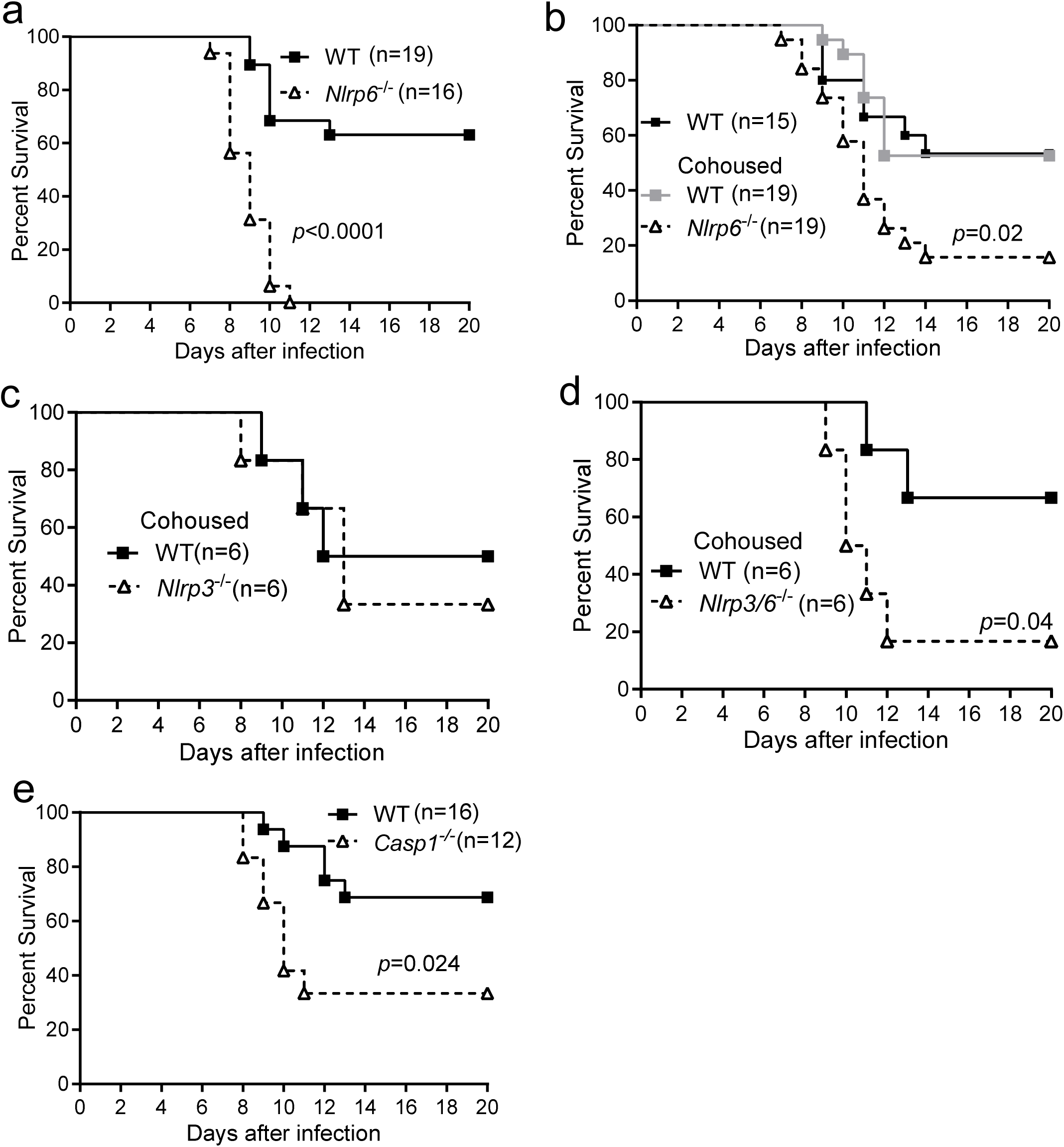
Knockout of *Nlrp6* renders mice more susceptible to lethal WNV infection. Age- and sex-matched C57BL/6 wild type (WT) and gene knockout mice are infected with 200 plaque forming units (PFU) of WNV via footpad. In the case of co-housing, newly weaned WT, and knockout mice (1:1 ratio) are maintained in the same cage for one month before infection. Shown are the survival curves of (**a, b, c**) 6-7 weeks and (**d, e**) 9 weeks old mice at the time of infection. The animal numbers and *p* values (by the Mantel-Cox log-rank test) are indicated in the graphs.

**Fig. 2.**
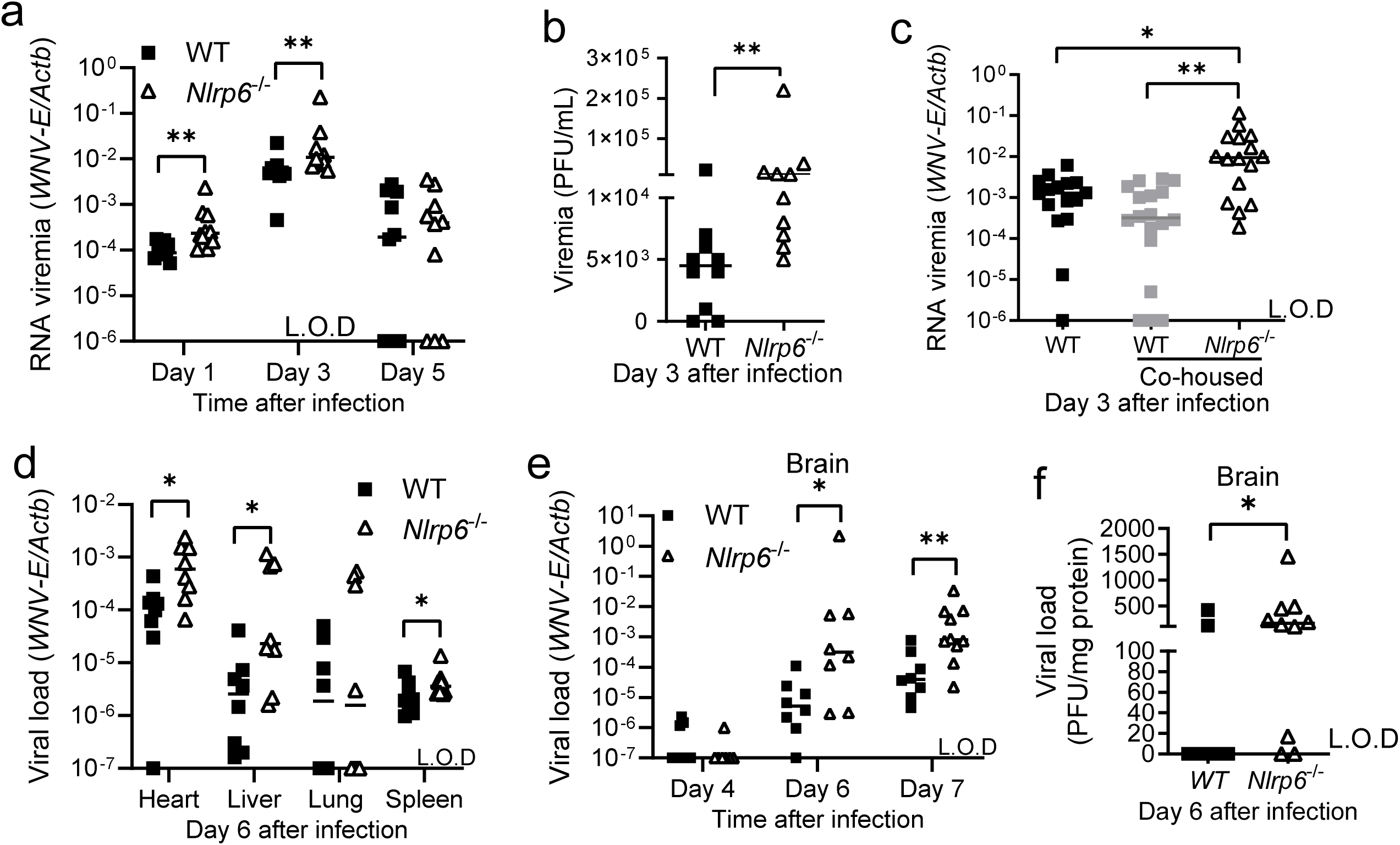
Deletion of *Nlrp6* leads to increased WNV replication. Age (6-7 weeks) - and sex-matched C57BL/6 wild type (WT) and *Nlrp6*^−/−^ mice are infected with 200 plaque forming units (PFU) of WNV via footpad. In the case of co-housing, newly weaned WT, and knockout mice (1:1 ratio) were maintained in the same cage for one month before infection. The viral RNA loads (WNV envelope E gene) in the (**a, c**) whole blood cells, (**d**) peripheral organs and (**e**) brain are quantified by quantitative RT-PCR and normalized with mouse beta actin (*Actb*) mRNA expression (as an internal control). The viral titers in the (**b**) serum and (**f**) brain are quantified by plaque forming assay. L.O.D, limit of detection. \**p*<0.05, \*\**p*<0.01 by non-parametric Mann-Whitney test. Each symbol represents one mouse, and the horizontal lines are the medians of the results.

**Fig. 3.**
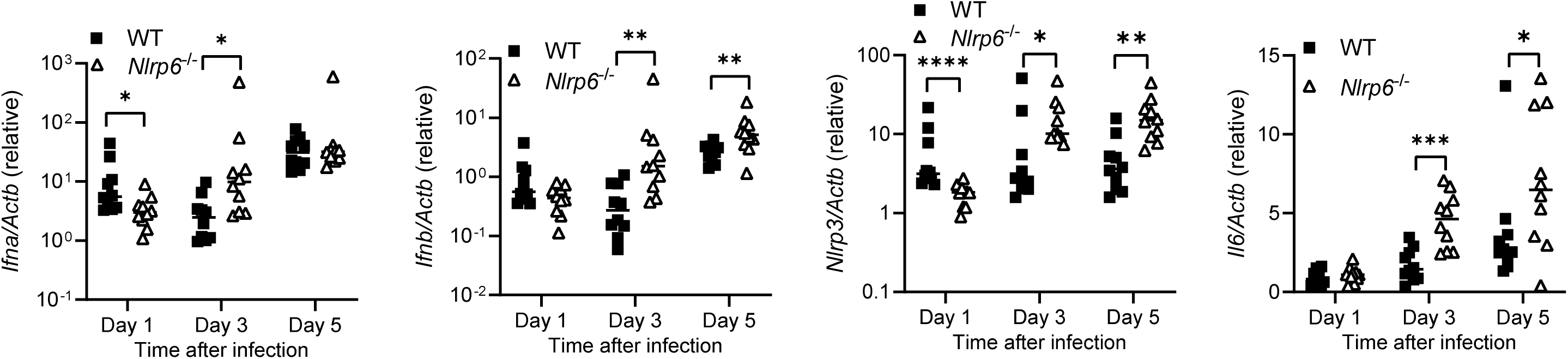
NLRP6 contributes to early type I IFN expression. Age (6-7 weeks) - and sex-matched C57BL/6 wild type (WT) and *Nlrp6*^−/−^ mice are infected with 200 plaque forming units (PFU) of WNV via footpad. The mRNA levels of indicated mouse genes in the whole blood cells are quantified by quantitative RT-PCR and normalized with mouse beta actin (*Actb*) mRNA expression (internal housekeeping gene). \**p*<0.05, \*\**p*<0.01 by non-parametric Mann-Whitney test. Each symbol represents one mouse, and the horizontal lines are the medians of the results.

**Fig. 4.**
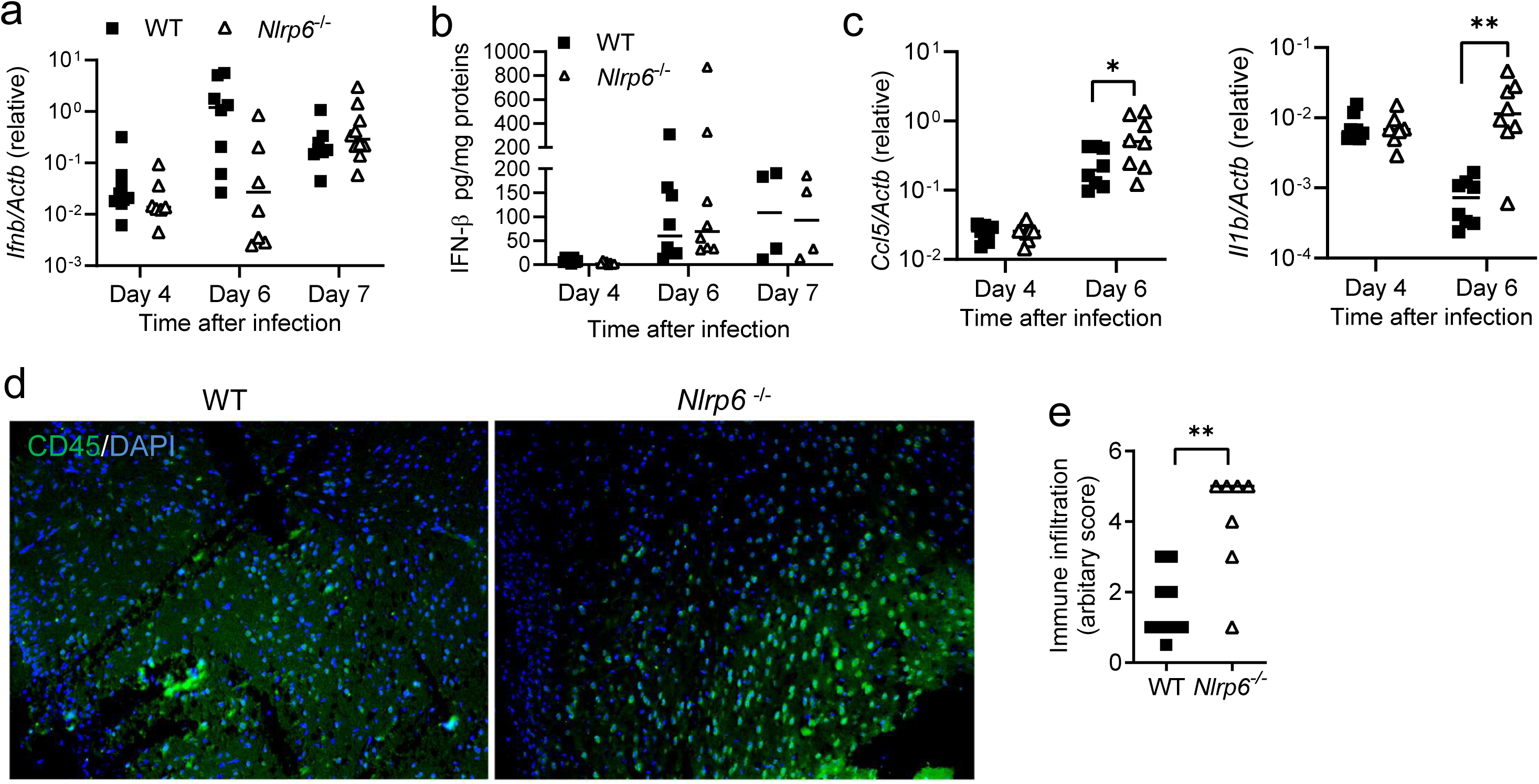
Knockout of *Nlrp6* leads to increased inflammation in the brain. Age (6-7 weeks) - and sex-matched C57BL/6 wild type (WT) and *Nlrp6*^−/−^ mice are infected with 200 plaque forming units (PFU) of WNV via footpad. (**a, c**) The mRNA levels of indicated mouse genes in the brain are quantified by quantitative RT-PCR and normalized with mouse beta actin (*Actb*) mRNA expression (as an internal control). (**b**) IFN-β protein expression in the whole brain homogenates is quantified by ELISA and expressed as pg/mg of total proteins. (**d**) shows the confocal microscopic images of total immune cells (CD45^+^, green) and DNA [4′,6-diamidino-2-phenylindole (DAPI), blue]. (**e**) shows the arbitrary scores of immune infiltrates from (**d**). \**p*<0.05, \*\**p*<0.01 by non-parametric Mann-Whitney test. Each symbol represents one mouse, and the horizontal lines are the medians of the results.

CD8^+^ T cells are important for clearing WNV from tissues and preventing viral persistence after the viremic stage ^30,31^ and NLRP6 promotes sepsis-induced T lymphocytic death ^18^. We next evaluated CD8^+^ T infiltration into the brain by immunofluorescence microscopy, and found that there were more CD8^+^ T cells in *Nlrp6*^−/−^ than WT brain on Day 6 *p.i.* (Fig.5a, b). We then purified splenic CD8^+^ T cells on Day 6 *p.i*., and evaluated viral loads and CD8^+^ T activation markers. WNV loads were lower in CD8^+^ T cells than all the other cells (CD8^−^), but comparable between WT and *Nlrp6*^−/−^ in each cell population. IFN-γ (*Ifng*) and perforin 1 (*Prf1*) mRNA levels were the same between WT and *Nlrp6*^−/−^ CD8^+^ T cells. However, Granzyme B (*Gzmb*) expression was significantly higher in *Nlrp6*^−/−^ than WT CD8^+^ T cells (Fig.5c, d). These results suggest that NLRP6 is non-essential for CD8^+^ T functionality, but could specifically regulate Granzyme B expression.

## DISCUSSION

NLRP6 is most abundantly expressed by the duodenum and small intestine in humans ^32^ and mice ^3^, consistent with its antiviral role in the intestine. Although less abundant in the liver, NLRP6 also plays a significant role in controlling mouse hepatitis virus infection there ^4^. Here, we have found that NLRP6 controls systemic peripheral WNV infection and dissemination to the central nervous system. The altered intestinal microbiota associated with *Nlrp6*^−/−^ does not affect WNV infection (Figs.1, 2), consistent with our previous study with an enteric RNA virus, encephalomyocarditis virus (EMCV) ^3^. However, NLRP6 controls EMCV infection only in the intestine, not systemically, when EMCV is inoculated via the intra-peritoneal route. The distinct roles of NLRP6 in controlling systemic WNV and EMCV infection may be due to different innate antiviral mechanisms. NLRP6 may induce both the type I/III IFN response and inflammasome signaling (via caspase-1) during RNA virus infection ^3,4^. Type I IFNs are crucial for suppressing systemic infection of numerous viruses including WNV ^29^ and EMCV ^33^, however, the role of caspase-1-mediated inflammasome signaling in viral infection varies with viral species. Indeed, caspase-1 protects mice against lethal WNV infection (Fig.1d), but not lethal EMCV infection ^3,34^. Additionally, with a highly efficient Internal Ribosome Entry Site (IRES) to translate its polyproteins, EMCV replicates significantly faster than WNV which uses a cap-dependent translation mechanism ^35,36^. This allows EMCV to more efficiently and rapidly evade NLRP6-elicited type I IFN response ^33^ and inflammasome signaling, particularly in non-intestinal cells where NLRP6 signaling is weak.

Mechanistically, NLRP6 may induce both the type I/III IFN responses and inflammasome signaling (via caspase-1) to restrict WNV infection. Indeed, NLRP6 contributes to type I IFN gene expression in the early stage of WNV infection (Fig.3, Day 1). While at the later stage (Fig.3, Days 3-5), the other WNV RNA-sensing pathways, mainly Retinoic Acid-Inducible Gene I (RIG-I) and Melanoma Differentiation-Associated Protein 5 (MDA5), may dominate and even overproduce type I IFNs because of increased viral replication in *Nlrp6*^−/−^ mice ^37^.

Moreover, signaling components of the inflammasome signaling pathways such as ASC ^38^ and caspase-1 (Fig.1d) ^26^ protect mice against lethal WNV infection. Both NLRP3 and NLRP6 can activate the inflammasome signaling during RNA virus infection, however, the role of NLRP3 in WNV infection is controversial. One study shows that NLRP3 is protective ^26^, while our work demonstrates a dispensable role for NLRP3 in WNV infection (Fig.1c) ^22^. Consistent with our results, caspase-1/11, but not NLRP3, is protective against lethal dengue virus infection (DENV, belonging to the *Orthoflavivirus* genus as WNV) ^39^. Rather, the NLRP3 inflammasome contributes to immunopathology during orthoflavivirus infection, including DENV, Zika virus and Japanese encephalitis virus ^40,41^. The contrasting roles of NLRP3 in different studies may lie in experimental conditions, especially timing and magnitude of NLRP3 activation. NLRP3 is protective early in influenza A virus infection, but pathogenic to mice later in infection ^42^. Notably, *Nlrp3* mRNA expression in blood cells is reduced early in WNV infection (Day 1 *p.i*.), but is increased later (Days 3, 5 *p.i*.) in *Nlrp6*^−/−^ animals (Fig.3). Similarly, CD8^+^ T cells are also a double-edged sword in WNV neuropathogenesis, depending on the virological and immunological context ^43^. Increased infiltration of CD8^+^ T cells into *Nlrp6*^−/−^ brain and expression of granzyme B by *Nlrp6*^−/−^ CD8^+^ T cells (Fig.5) may exacerbate neuronal death by apoptosis ^44^.

**Fig. 5.**
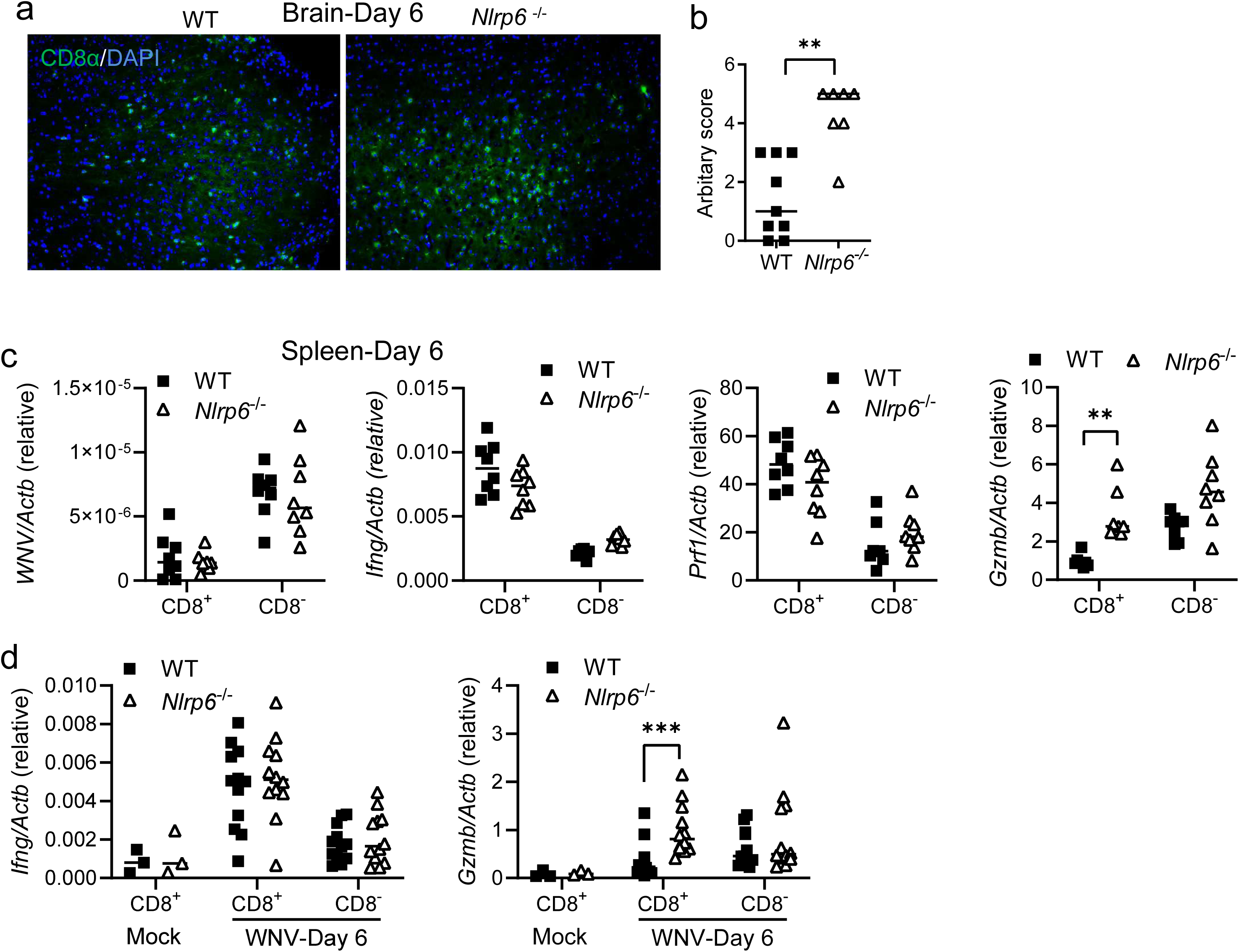
Nlrp6 deficiency leads to increased Granzyme B expression by CD8^+^ T cells. Age (6-7 weeks) - and sex-matched C57BL/6 wild type (WT) and *Nlrp6*^−/−^ mice are infected with 200 plaque forming units (PFU) of WNV via footpad. (**a**) shows the confocal microscopic images of CD8^+^ T cells (green) and DNA [4′,6-diamidino-2-phenylindole (DAPI), blue] from the brain On Day 6 after infection. (**b**) shows the arbitrary scores of CD8^+^ T infiltration from (**a**). (**c, d**) The mRNA levels of indicated mouse genes in the splenic CD8^+^ T cells and all the other cells (CD8^−^) are quantified by quantitative RT-PCR and normalized with mouse beta actin (*Actb*) mRNA expression (internal housekeeping gene). Mock, no WNV infection. \*\**p*<0.01, \*\*\**p*<0.001 by non-parametric Mann-Whitney test. Each symbol represents one mouse, and the horizontal lines are the medians of the results.

Like NLRP3, the NLRP6 inflammasome can be activated directly or indirectly by viral RNA, bacterial PAMPs, and microbial metabolites ^6^. Viral RNA binding to NLRP6 can also trigger MAVS signaling, leading to type I/III IFN expression as a potent early antiviral response in intestinal epithelial cells and hepatocytes ^3,4^. The multitasking feature of NLRP6 is probably owed to its ability to form a liquid-like condensed complex with different PAMPs and protein partners, known as liquid-liquid phase separation (LLPS) ^4^. Moreover, the NLRP6 inflammasome may be activated by cellular danger signals, such as endolysosomal damage ^45^, which can be caused by various microbial infections and sterile insults.

In summary, our study suggests that NLRP6 controls systemic WNV infection via both the inflammasome signaling and an early IFN-I response. However, the source of NLRP6 signaling and mechanism underlying NLRP6-mediated inhibition of granzyme B expression during WNV infection remain unanswered and warrant further investigation.

## MATERIALS AND METHOHDS

### Animal Research Ethic Statement

This study complies with all relevant ethical regulations and the study protocol was approved by the Institutional Biosafety Committee (IBC) and the Institutional Animal Care and Use Committee at Yale University, adhering to federal and Connecticut laws.

### Antibodies, Cell lines, and Viruses

Rat anti-mouse CD45 monoclonal antibody (Clone IBL-3/16, Cat # MCA1388) and anti-mouse CD8α monoclonal antibody (Clone YTS105.18, Cat# MCA 1108) were obtained from Bio-Rad Life Science (Hercules, CA 94547, USA) and goat anti-Rat IgG (Alexa Fluor 488) (Cat# A-11006) from ThermoFisher Scientific (Waltham, MA 02451, USA). Anti-Mouse CD16/CD32 (Cat# 553141, Clone 2.4G2) was from BD Biosciences (San Diego, CA 92130, USA). Mouse CD8α (Ly-2) MicroBeads for positive selectin of CD8α^+^ T cells (Cat# 130-117-044) was purchased from Miltenyi Biotec ( Bergisch Gladbach, Germany). Vero cells (African green monkey kidney cells, Cat# CCL-81) were purchased from the American Type Culture Collection (ATCC) (Manassas, VA 20110, USA). West Nile virus (WNV) CT-2741 was initially isolated from naturally infected wild birds by the Connecticut Agricultural Experiment Station (New Haven, CT 06511, USA) and was amplified in Vero cells.

### Mouse Infection and Monitoring

*Casp1*^−/− 46^, *Nlrp6*^−/− 9^ , and *Nlrp3*^−/− 47^ mouse strains were kindly provided by Richard Flavell at Yale University. *Nlrp3*^−/−^ and *Nlrp6*^−/−^ were cross-bred to produce double *Nlrp3*^−/−^ *Nlrp6*^−/−^ . The wild-type line (WT), C57BL/6 (Stock # 000664), was purchased from the Jackson Laboratory (Bar Harbour, Maine, USA). In each infection experiment, age- and sex-matched mice (6- to 9-weeks old at the time of infection) were used. In some experiments, WT and knockout animals (3-4 weeks old) were co-housed at 1:1 ratio for one month to equilibrate their intestinal microbiota prior to infection. Two hundred plaque-forming units (PFU) of WNV [prepared in 100 μL of sterile 5% gelatin in phosphate-buffered saline (PBS)] were inoculated into one footpad subcutaneously in a Biosafety Level 3 animal facility. Animals were monitored daily for 20 days. When tissues were harvested for immunological and virologic analyses, animals were perfused thoroughly with ice-cold PBS under anesthesia.

### Plaque-Forming Assay

Quantification of infectious viral particles in sera and homogenized tissues were performed with Vero cell monolayers according to our recent publication ^48^. Briefly, healthy Vero cells were seeded into 6-well culture plates (∼ 6×10^5^/well) and grown overnight to 100% confluency in a complete growth medium [Dulbecco’s Modified Eagle Medium (DMEM) (#11995-065, Gibco via ThermoFisher) supplemented with 10% fetal bovine serum (FBS) (Cat # A52564-01), 1x Penicillin-Streptomycin (Cat # 15140-122) at 37°C, 5% CO_2_. Viral samples (appropriately diluted in DMEM) were incubated with the confluent Vero cells at 37°C, 5% CO_2_ for 2 h. The inocula were then removed and replaced with the complete growth medium with 1% SeaPlaque agarose (Cat # 50100, Lonza Group AG, Basel, Switzerland). The cells were incubated at 37°C, 5% CO_2_ for 3 days, and on the fourth day, the cells were stained with Neutral Red overnight (Cat # N2889, MilliporeSigma, St. Louis, MO 63103, USA).

### Reverse Transcription and Quantitative PCR

Total RNA was extracted from total blood (∼20µL) and homogenized mouse tissues with a Qiagen RNeasy kit (Cat # 74104, Qiagen LLC, Germantown, MD 20874, USA). Reverse transcription of RNA into complementary DNA (cDNA) was performed using the iScript cDNA Synthesis kit (Cat # 170-8891, Bio-Rad, Hercules, CA 94547, USA). Quantitative PCR (qPCR) was performed with gene-specific primers and the iTaq Universal SYBR Green Supermix (Cat # 172-5121, Bio-Rad, Hercules, CA 94547, USA). Results were calculated with standard curves or the –ΔΔCt method, where a housekeeping gene, beta-actin (*Actb*), was used as an internal control. The qPCR primers for WNV envelope gene (E), mouse *Actb*, *Ifna*, *Ifnb* ^22^, *Il6*, *ifng*, *Il1b* and *Ccl5* ^49^ were reported in our previous studies. The primers for mouse *Prf1* were Forward 5’-TGGAATGTTCAACTGGCTTCTCCC-3’ and Reverse 5’-GGCATTGCAGGGCTGAGGCA-3’, for mouse *Gzmb* were Forward 5’-CTGGGACCTAGGCGGCCTTCC -3’ and Reverse 5’-TCGCCTCAGGCTGCTGATCCTT-3’

### Immunofluorescence Microscopy

Mouse brain tissues were fixed in 4% (vol/vol) paraformaldehyde, sectioned in paraffin (4-5 µm), and mounted on glass slides. After being de-paraffinized and re-hydrated, the tissue sections were boiled in 10 mM sodium citrate (pH 6.0) for 20 min for antigen retrieval, permeabilized in 0.2% Triton X-100 in PBS for 15 min and blocked in a blocking buffer (5% goat serum, 0.05% Triton X-100, in PBS) for 30 min at room temperature. The tissue sections were incubated with a Fc blocker (Cat# 553141, BD Biosciences) for 10 min at 4°C, then with a rat anti-mouse CD45 (Clone IBL-3/16, Cat # MCA1388) or anti-mouse CD8α (Clone YTS105.18, Cat# MCA 1108, Bio-Rad Life Science) at 1:100 dilution in the blocking buffer at 4°C overnight. The sections were washed with PBST (0.05% Triton X-100 in PBS) three times and then incubated with a goat anti-rat IgG conjugated with Alexa Fluor 488 (Cat# A-11006, ThermoFisher Scientific) at 1:200 dilution in blocking buffer for 1 hr at room-temperature. The sections were washed with PBST three times and mounted in ProLong™ Gold Antifade Mountant with DNA Stain DAPI (Cat# P36931, ThermoFisher Scientific). Images were acquired with a Zeiss fluorescence microscope and scored 0–5, where 5 represents the greatest number of CD45/CD8 positive cells.

### Magnetic-Activated Cell Sorting (MACS)

Mice were perfused thoroughly with ice-cold PBS under anesthesia. Spleen was collected and homogenized in ice-cold PBS. Tissue homogenates were filtered through 40 μm strainers and centrifuged briefly to pellet cells. After red blood cells were lyzed, cells were counted and resuspended in 90 μL of MACS buffer per 10 total cells. Ten microliters of CD8α (Ly-2) MicroBeads (Cat# 130-117-044, Miltenyi Biotec) per 10 total cells were added to the cell suspension and mixed well. The mix (≥500 μL) was incubated for 10 min at 4°C and applied to a pre-equilibrated MACS column in the magnetic field of a suitable MACS Separator. The flowthrough was collected, and the column was washed with MACS buffer and flowthrough was collected. Cells in both flowthroughs were CD8a^−^ cells. The column was removed from the MACS Separator and remaining CD8a^+^ cells attached to MicroBeads were flushed out with MACS buffer.

### Statistical Analysis

The sample sizes chosen for animal experiments in this study were estimated according to our prior experience in similar sets of experiments and power analysis. All animals were included, and no method of randomization was applied. The scatter plot and survival graphs were made with GraphPad Prism and *p* values were analyzed by nonparametric Mann-Whitne or Kruskal-Wallis test. *p* ≤ 0.05 was considered statistically significant.

## FOOTNOTES

## Acknowledgements

We thank Prof. Richard Flavell, Ph.D. at Yale University for providing all the knockout mouse lines.

## Author Contributions

T.G. and P.W. performed most experimental procedures, acquired and analyzed the data. Z.W. and B.F. assisted T.G. and P.W. and/or provided technical support. E.F. provided research funding support. P.W. conceived, designed the study, and wrote the manuscript. All the authors reviewed and/or modified the manuscript.

## Declaration of Interests

The authors declare no competing financial and non-financial interests.

## Notes

### Competing Interest Statement

The authors have declared no competing interest.

